# Imbalanced cccDNA Turnover and Reduced cccDNA Burden in Most Infected Cells Across *In Vivo* and *In Vitro* HBV Infections

**DOI:** 10.64898/2026.12.27.776988

**Authors:** Bai-Hua Zhang, Yuanping Zhou, Yongping Chen, Chun Mun Loke, Stephen Horrigan, Natarajan Ayithan, Xiaoxuan Fan, Yukun Wu, Fabien Zoulim, Jianming Hu, Yong-Yuan Zhang

## Abstract

**Background and Aims:** Clinical evidence shows that HBV covalently closed circular DNA (cccDNA) turnover occurs frequently during chronic infection. Because cccDNA turnover reflects the balance between loss and replenishment, replenishment that fails to match loss leads to imbalanced turnover and a reduced cccDNA burden. This study aimed to determine whether infected hepatocytes maintain at least one copy of cccDNA per cell across *in vivo* and *in intro* HBV infections.

**Approach and Results:** *In vivo and in vitro* HBV-infected hepatocytes were sorted singly or in bulk by flow cytometry using forward scatter (FSC) and viral marker staining. Cellular hepatitis B surface antigen (HBsAg) was measured by mean fluorescence intensity, and cccDNA was quantified by digital PCR Imbalanced turnover was defined as an average cccDNA level <1 copy/cell in infected populations. Whereas 85%–92% of low-FSC hepatocytes contained detectable cccDNA, up to 53% of high-FSC hepatocytes had detectable relaxed circular DNA (rcDNA) without detectable cccDNA. Furthermore, cccDNA levels were significantly lower in higher-FSC, higher-HBsAg cells than in lower-FSC, lower-HBsAg cells. Across most HBsAg-positive, HBc-positive, and double-positive populations, average cccDNA levels were <1 copy/cell.

**Conclusions:** HBsAg-positive cells with higher intracellular HBsAg levels more frequently exhibit greater cccDNA turnover than those with lower HBsAg levels. Because average cccDNA levels fell below 1 copy/cell across most infected populations, replenishment appears insufficient to restore even a single copy per cell after loss, thereby lowering the cccDNA burden. This imbalanced turnover represents a biological vulnerability favoring cccDNA depletion and warrants therapeutic exploration toward an HBV cure.

## Introduction

Successful hepatitis B virus (HBV) infection depends on the formation of covalently closed circular DNA (cccDNA) within the host cell nucleus, with at least one copy expected per infected cell. As the transcriptional template for all viral RNAs ^1^, cccDNA is essential for viral replication and persistence. Traditionally, cccDNA has been regarded as a stable episomal reservoir, leading to therapeutic strategies aimed at directly targeting and eliminating it ^2^.

However, clinical evidence does not support this model of static stability. Numerous studies have reported that wild-type (WT) viral populations in blood, as well as cccDNA in the liver, can be cleared and replaced by mutant populations under both treated and untreated conditions ^3–7^. Complete cccDNA turnover in HBV-infected human livers can occur in as little as a few weeks ^7^. These observations indicate a dynamic rather than static cccDNA status during chronic HBV infection.

In support of this, clinical studies show that nucleos(t)ide analogue (NA) therapy reduces intrahepatic cccDNA levels by 1 to 2.9 log₁₀, depending on treatment duration ^8–13^. Because NAs do not directly degrade cccDNA but instead inhibit rcDNA synthesis, thereby impeding cccDNA replenishment. The observed decline underscores ongoing cccDNA loss from infected cells that becomes detectable once replenishment is blocked. Indeed, blocking replenishment alone would not reduce cccDNA levels without concomitant loss. Moreover, NA therapy normalizes ALT levels in most treated patients ^14,15^, implying that cccDNA loss may not strictly depend on hepatocyte destruction and could represent a virologic event.

cccDNA turnover reflects the balance between loss and replenishment, and efficient replenishment is required to maintain at least one copy per infected cell. cccDNA replenishment comprises two pathways: intracellular recycling of *de novo*-synthesized rcDNA, which can be blocked by intracellular inhibitors such as NA therapy ^8–13^, and extracellular *de novo* infection, which can be blocked by extracellular blockers such as HBVZ10 ^16,17^. It remains unclear whether replenishment efficiency matches loss. Efficient replenishment would heighten the challenge of eliminating cccDNA, whereas inefficient replenishment that lowers the cccDNA burden would facilitate viral clearance.

HBV-infected cells can be heterogeneous with respect to infection stage and intracellular levels of viral products. In studying cccDNA biology, identifying which infected subpopulations are more likely to undergo active cccDNA turnover can help elucidate the underlying mechanisms, which could potentially be harnessed pharmacologically to accelerate cccDNA loss or elimination.

This study aimed to determine which infected cell populations exhibit greater cccDNA turnover and whether cccDNA replenishment is efficient enough to maintain at least one copy per cell. We found that significantly lower cccDNA levels were more frequently detected in infected cells with higher HBsAg levels than in those with lower HBsAg levels, suggesting that cccDNA in cells with higher HBsAg accumulation may be more susceptible to turnover. Most importantly, average cccDNA levels across most infected populations were <1 copy/cell. Such low levels indicate not only cccDNA loss but also inefficient replenishment, that is, imbalanced cccDNA turnover in which replenishment lags behind loss. This imbalanced turnover reflects an inherent vulnerability of HBV persistence and warrants therapeutic exploration toward achieving cccDNA elimination.

## Materials and Methods

### Ethics statement

The animal experiment protocol (NLS 23-01-005) was approved by the Institutional Animal Care and Use Committee (IACUC) of Noble Life Sciences (Sykesville, MD), the contract research organization responsible for animal housing and experimentation. The IACUC-approved protocol was submitted to and approved by the Animal Care and Use Review Office (ACURO), U.S. Army Medical Research and Development Command, prior to initiating the animal experiment. All animal work was conducted in accordance with ACURO guidelines for the use of animals in research, development, testing, evaluation, and training.

### Overview of samples and assays

Investigating cccDNA levels in single and bulk hepatocytes requires robust assays capable of accurately counting infected cells while sensitively detecting as few as a single copy of cccDNA. Here, we combined flow cytometry-based single-cell and bulk sorting with QuantStudio Absolute Q digital PCR (ABQ dPCR) to quantify the cccDNA burden across distinct infected populations from two *in vivo* studies (uPA/SCID chimeric mice with humanized livers) and three *in vitro* primary human hepatocyte infection experiments.

### HBV infection of chimeric mice

uPA/SCID chimeric mice with humanized livers were purchased from PhoenixBio USA. All mice were inoculated intravenously with 0.1 mL of inoculum containing approximately 1 × 10⁷ copies of HBV DNA viral genomes (vg) per mouse.

### HBV in vitro infection

Cryopreserved or freshly plated primary human hepatocytes (PXB cells) isolated from humanized livers of uPA/SCID chimeric mice (the same donor cells used for transplantation to generate humanized livers) were acquired from PhoenixBio ^18^. The vendor verifies that 95% of supplied cells are human hepatocytes. Cultured cells were inoculated at a multiplicity of infection (MOI) of 500:1 in the presence of 4% PEG8000 ^18^. Cells were collected at different time points for staining, flow cytometric analysis, and sorting.

### Monitoring HBV infection in mice

Blood was collected tri-weekly for quantification of serum HBV DNA (qPCR, home assay with standards calibrated with ABQ dPCR ^19^) and HBsAg (GS HBsAg EIA 32591, Bio-Rad).

### Single-cell isolation and flow cytometry

Livers were initially perfused at five time points: weeks 11, 19, 23, 32, and 34 PI. To validate the findings from the *in vitro* infections, an additional three mice from an independent *in vivo* infection experiment were perfused on day 110 PI (week 16 PI). Liver perfusion and single-cell suspensions were prepared using a two-step collagenase perfusion technique ^19^. Hepatocytes were analyzed and sorted using a 5-laser Cytek Aurora CS Sorter (Cytek Biosciences). Cells were gated based on forward scatter (FSC) and side scatter (SSC) to differentiate populations by size and intracellular complexity.

### Daily instrument standardization and calibration

Prior to every sorting session, the 5-laser Cytek Aurora CS cell sorter was calibrated using standard quality control (QC) beads via SpectroFlo software. The automated daily QC protocol dynamically adjusts detector gain/voltage settings to ensure that calibration beads exhibit consistent median fluorescence and scatter intensities across days. This automated normalization compensates for daily instrument drift, guaranteeing consistent and reproducible baseline FSC and SSC output signals throughout the multi-week study. *Manual gain optimization:* For the initial samples (mice 502 and 509), the FSC gain was set to 100. To optimize the dynamic range, the FSC gain was manually adjusted to 120 for all subsequent samples and maintained near 120, fluctuating minimally only as directed by the automated daily QC software to keep bead target signals constant.

To ensure data integrity, small debris and dead cells were excluded from the primary FSC/SSC gate. Doublets were systematically eliminated using an FSC-Area (FSC-A) versus FSC-Height (FSC-H) plot. Only verified singlet events were collected during sorting for downstream digital PCR (dPCR) analysis.

### Staining infected cells

Briefly, trypsinized or perfused cells were fixed and permeabilized with Cyto-Fast fix solution and Cyto-Fast perm/wash solution (750000133 and 750000135 BioLegend), respectively. Then, the fixed/permeabilized cells were stained with FITC conjugated rabbit anti-HBs antibody (PA1-73086, ThermoFisher), Alexa fluor 647 (AF647) conjugated mouse anti-HBc antibody (10E11, Santa Cruz Biotechnology) or both in 100μl volume containing one million cells (standardized). Controls included uninfected cells with and without staining, unstained infected cells, and singly stained cells with anti-HBs or HBc antibody.

### Gating and sorting HBsAg positive cells

HBsAg positive cells were first separated from non-positive cells, the doublets were excluded through FSC-A vs FSC-H gates. The unstained cells exhibited 3 distinct autofluorescence signatures. These heterogeneous autofluorescence profiles were identified and extracted during the unmixing process and are represented as AF P1, AF P2, and AF P3. UltraComp eBeads™ Spectral Unmixing Beads (ThermoFisher Scientific, Cat#U20250) were used for staining with FITC conjugated rabbit anti-HBs antibody or AF647 conjugated mouse anti-HBc antibody to obtain single color references. The HBsAg positive population was gated from AFP2 vs HBsAg plot, and further divided into P1, P2 and P3 populations for the *in vitro* infection experiment 1 and the 2^nd^ *in vivo* infection and into P1, P2, P3, and P4 populations in the *in vitro* infection experiment 2. Bulk cells were sorted from each population. The numbers of sorted cells were recorded.

### Total nucleic acids extraction

Total nucleic acids were isolated through proteinase K digestion and phenol extraction procedures^20^. For HBV RNA detection, a portion of samples were digested with RNase free DNase I (M0303, New England Biolabs). For duplex dPCR, a portion of samples were cut with NcoI-HF (R3193, New England Biolabs) to linearize cccDNA molecules.

### ABQ duplex digital PCR (dPCR)

To simultaneously quantify cccDNA and rcDNA within single cells, we employed an ABQ duplex dPCR assay. Briefly, deposited cells were digested with Proteinase K, and the released DNA was subsequently linearized using NcoI. This linearized HBV DNA was then subjected to ABQ duplex dPCR using FAM-labeled probes for cccDNA and CY5-labeled probes for rcDNA detection. Detailed information regarding the duplex dPCR principles, primer and probe sequences, master mix compositions, instrumentation, data analysis, and control experiments has been previously described^19^. The efficiency of the NcoI cut HBV DNA plasmid in preventing rcDNA primers/probe from amplification, specificity of duplex dPCR in detection of uninfected cells, and intra-assay variation and reproducibility of the duplex dPCR are demonstrated in Supp Figure 1-3.

**Figure 1.**
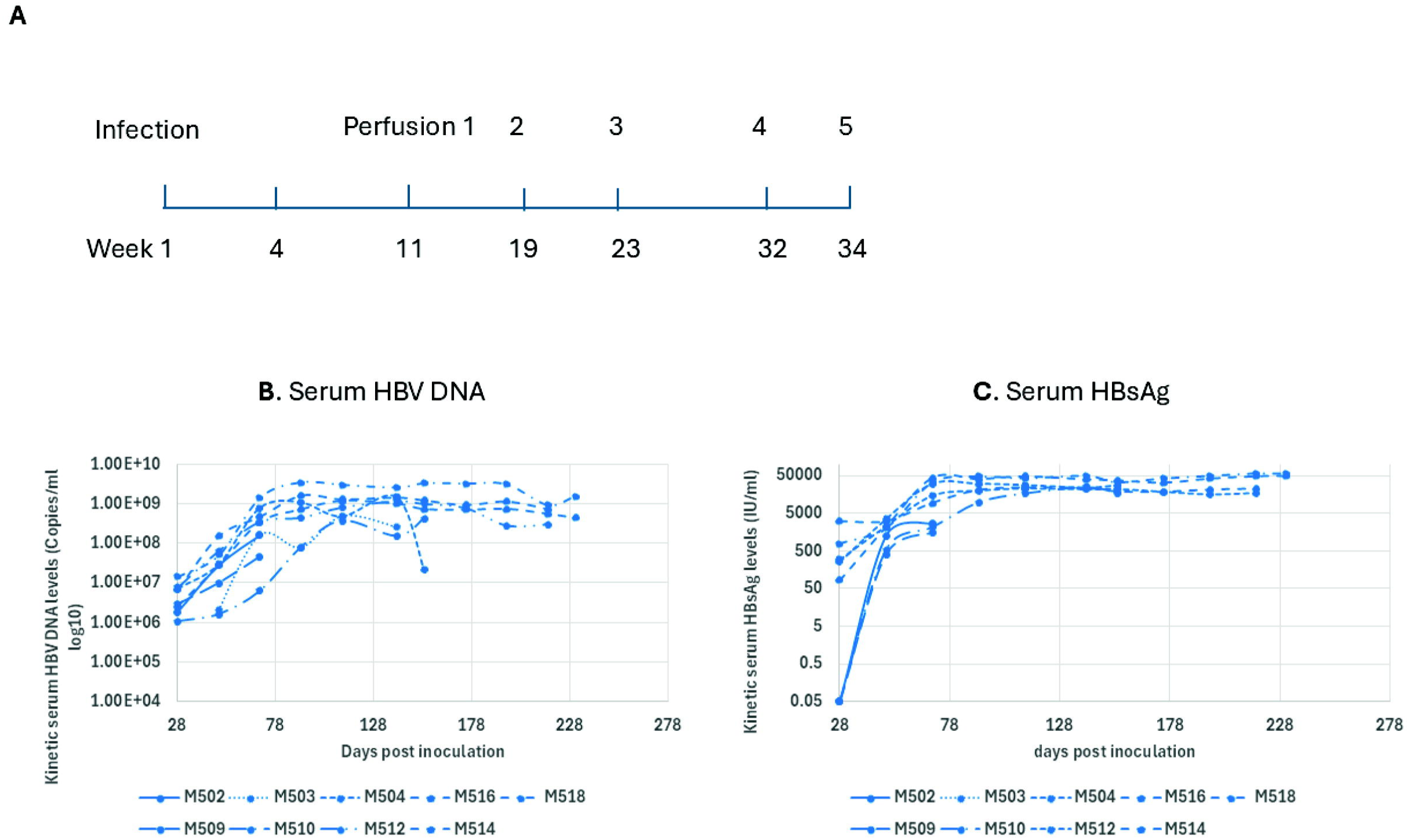
In vivo infection procedures and kinetic levels of serum HBV DNA and HBsAg among infected chimeric mice. (A) Schematic illustration of the time course and perfusion schedules. (B) Kinetic serum HBV DNA levels (copies/mL). (C) Kinetic serum HBsAg levels (IU/mL). M502, M509, etc. denote mouse IDs.

### Definition of imbalanced cccDNA turnover

Because establishing HBV infection requires at least one copy of cccDNA per cell, infected hepatocytes are expected to contain ≥1 copy of cccDNA. Balanced cccDNA turnover would therefore maintain at least one copy per infected cell. We operationally defined imbalanced cccDNA turnover as an average cccDNA level below 1 copy/cell in bulk-sorted HBsAg-positive, HBc-positive, or double-positive cell populations. Because turnover reflects the net balance of loss and replenishment, imbalanced cccDNA turnover indicates that replenishment is too inefficient to match and restore levels after cccDNA loss.

### Statistical Analysis

Average cccDNA levels (copies/cell) in bulk sorted infected cells were calculated as the follows: Average total cccDNA copies (determined by ABQ dPCR) were divided by the sorted numbers of HBsAg-positive, HBc-positive or double positive cells recorded by cell sorter.

Differences in FSC, SSC, and FITC geometric means between two groups were compared using a Student’s t-test; *p* < 0.05 was considered statistically significant. The association between detectable cccDNA and cell FSC was assessed using a mixed-effects logistic regression model with individual mouse as a random effect to estimate odds ratios (ORs). Bonferroni adjustment was applied for multiple comparisons, with p < 0.025 considered statistically significant.

## Results

This study comprised three stages: (1) cccDNA detection in individually sorted cells isolated from perfused livers (animal experiment 1); (2) cccDNA quantification in bulk-sorted infected cells from three *in vitro* infections; and (3) validation of the *in vitro* findings in bulk-sorted infected cells from an independent *in vivo* infection.

### Rationale for analyzing infected cells upon or after peak infection in animal experiment 1

At project initiation, our understanding of peak HBV infection and the subsequent persistent phase comprised two aspects: (1) HBV replication reaches maximal levels, as judged by average cccDNA, rcDNA, and envelope protein (HBsAg) levels in infected cells ^19^; and (2) most hepatocytes are HBsAg-positive by liver section staining. Therefore, most hepatocytes isolated upon or after peak infection are expected to be HBV-infected. We aimed to establish whether individual infected cells contain detectable cccDNA at the single-cell level, using both cccDNA and rcDNA as infection markers.

A cohort of 9 uPA/SCID chimeric mice with humanized livers was inoculated with HBV at week 1 (Figure 1A). HBV infection peaked approximately on day 91 PI, as evidenced by peak serum HBV DNA and HBsAg levels, and then entered a persistent phase in which both markers remained steady (Figure 1B–C). Individual hepatocytes were harvested via liver perfusion at weeks 11 (mice 502 and 509), 19 (mouse 503), 23 (mice 504 and 510), 32 (mice 512 and 514), and 34 PI (mice 516 and 518) for single-cell analysis. Flow cytometry-based sorting was chosen over limiting dilution because it provides superior accuracy and allows gating and sorting of target cell populations for analysis.

### Varied cccDNA prevalences in infected cells

#### 1. 92% of cells with lower FSC contained detectable cccDNA

Flow cytometric analysis (FSC vs. SSC) identified a distinct, dense population of healthy hepatocytes clearly resolved from cellular debris and dead cells. This dense population was absent from two uninfected cell samples isolated from humanized chimeric mouse livers provided by PhoenixBio (Figure 2A, uninfected mouse 4610). Across five mice analyzed at weeks 11, 19, and 23 PI, this population exhibited relatively lower FSC values, with most cells distributed between 1,048,600 and 2,097,200. The FSC geometric mean for these five gated populations was 1,202,418, and the SSC geometric mean was 580,185 (for the initial five mice, Table 1A; Figure 2B–F).

**Figure 2.**
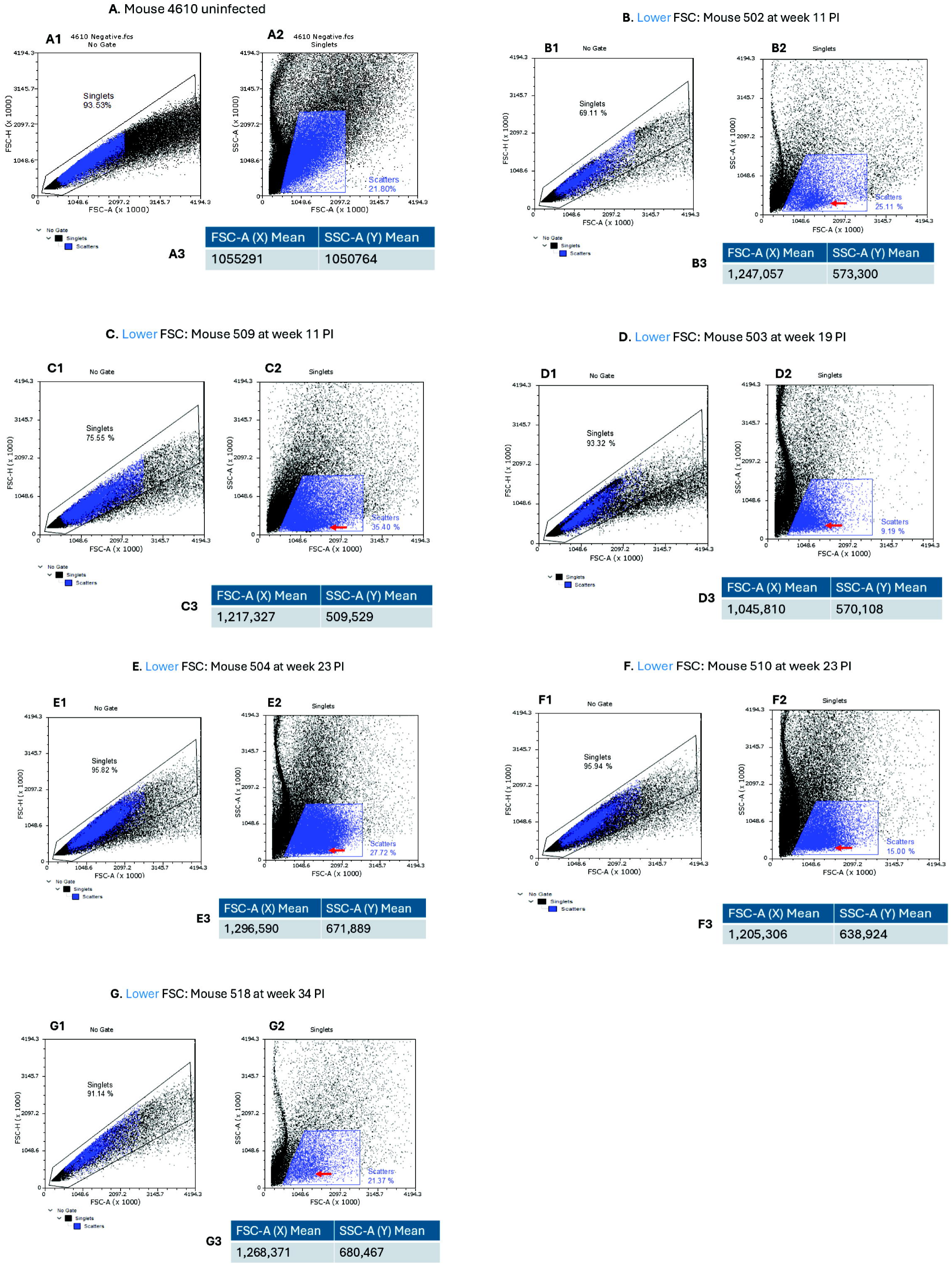
Gated dense population comprising cells with lower FSC values. Isolated cell populations were analyzed by Cytek Aurora CS Sorter and displayed on FSC-Area and SSC-Area. A dense population with low FSC that was healthy and clearly separated from cell debris and dead cells was gated for sorting. FSC voltages are listed in Table 1A. Panels A–G represent cells isolated from uninfected mouse 4610 (A) and infected mice 502 (B), 509 (C), 503 (D), 504 (E), 510 (F), and 518 (G). Each panel displays: (1) singlet gating; (2) gated dense population with lower SSC (B–G; in A, a higher-SSC region is shown because the dense population is absent in uninfected liver); and (3) geometric mean FSC-A and SSC-A values. Red arrow points to the dense population.

##### Single-cell duplex dPCR analysis

This dense population from each of the 5 mice was gated and single cells were sorted into individual wells of 96-well plates. Duplex dPCR was used to analyze 355 HBV-positive single cells. A deposited cell was counted as HBV-infected if cccDNA, rcDNA, or both were detected. Notably, 86% (306/355) contained detectable cccDNA alone (ranging from 1 to 7 copies, predominantly 1 copy), and 6% (21/355) exhibited dual positivity for both cccDNA and rcDNA. Together, 92% (327/355) of the analyzed population was cccDNA-positive, while only 8% (28/355) contained rcDNA alone (Table 1B; Supplemental Tables 1–5). These findings suggest that cccDNA may have been recently formed without turnover, or that replenishment is efficient enough to maintain at least one copy per cell in most lower-FSC cells.

#### 2. Significant reduction in cccDNA prevalence in cells with higher FSC

In mice 512 and 514 (analyzed at week 32 PI), the dense hepatocyte population exhibited a rightward shift along the FSC axis, distributed primarily around 2,047,200 with a geometric mean FSC-A of 1,576,976 and SSC-A of 731,193 (Figure 3A–B; Table 1A). The difference in FSC geometric mean between Figures 2 and 3 was highly significant (*p* = 0.0009), whereas the difference in SSC geometric mean was not (*p* = 0.23; Figure 3C). Among 227 cells with higher FSC analyzed, cccDNA alone was detectable in only 39% (89/227), and an additional 8% (18/227) were dual-positive, bringing total cccDNA positivity to 47% (107/227). Conversely, 53% (120/227) contained detectable rcDNA without cccDNA (Table 1C; Supplemental Tables 6–7), a marked reduction in cccDNA prevalence compared with lower-FSC cells. This suggests that up to 53% of higher-FSC cells either recently acquired rcDNA through *de novo* infection prior to cccDNA formation or had already lost cccDNA without subsequent replenishment, indicative of imbalanced cccDNA turnover.

The difference in cccDNA positivity between these two hepatocyte populations was statistically significant (*p* < 0.0001; Table 1D).

**Figure 3.**
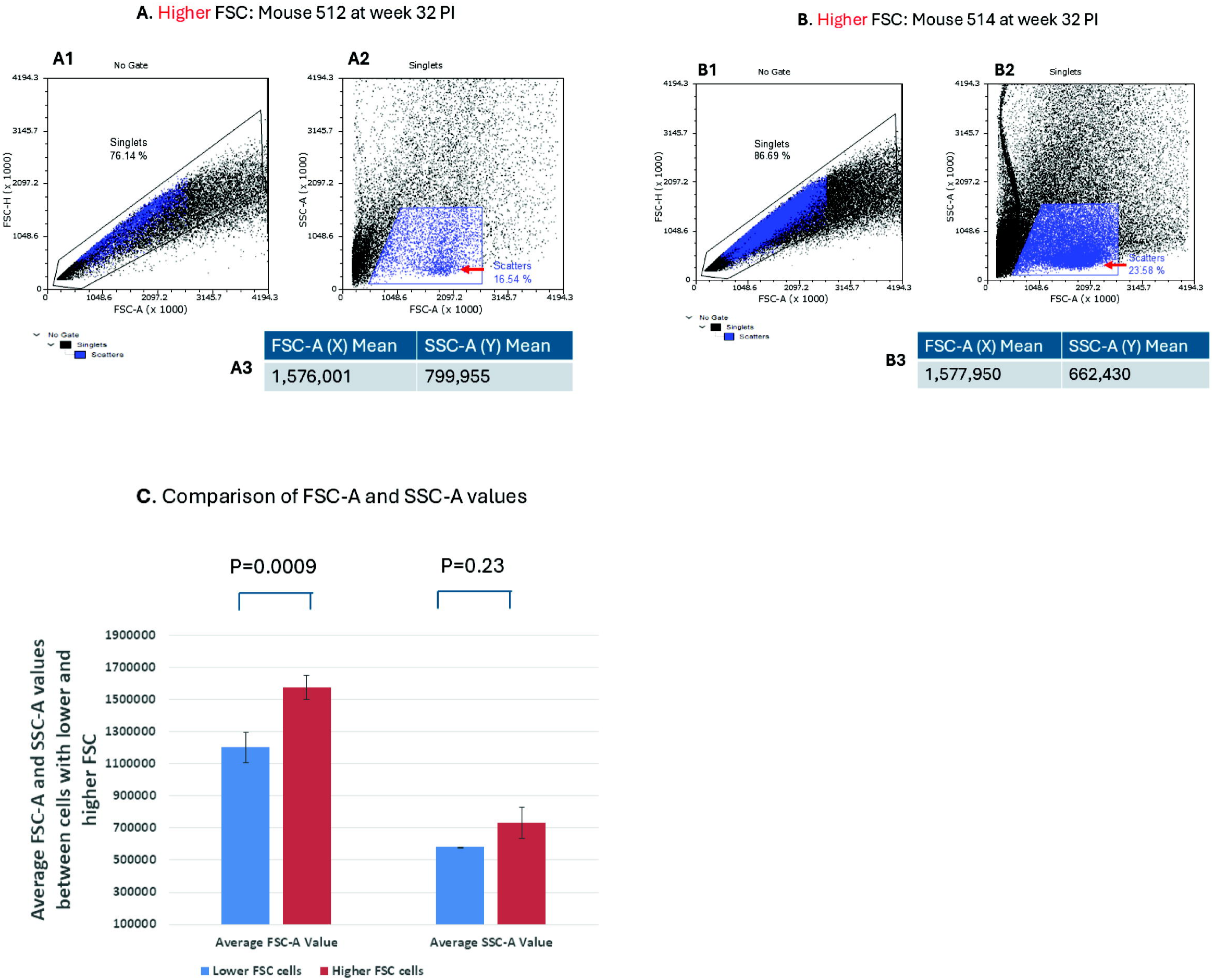
Gated dense population comprising cells with higher FSC values. Isolated cells were analyzed on the same Cytek Aurora CS Sorter and displayed on the same FSC-A versus SSC-A plots as Figure 2. Both dense populations shifted rightward along the FSC axis compared with Figure 2. Panels A and B represent mice 512 and 514, respectively; FSC gains are listed in Table 1A. Each panel shows: (1) singlet gating; (2) gated dense population (red arrow); and (3) geometric mean FSC-A and SSC-A values. (C) Comparison of FSC-A and SSC-A geometric means between lower-FSC and higher-FSC groups (Student’s t-test; p < 0.05 considered statistically significant).

#### 3. Reproducible high cccDNA prevalence in hepatocytes with lower FSC

We extended our analysis to two additional mice (516 and 518) at week 34 PI. The primary healthy hepatocyte population was again situated at a lower FSC position (approximately 1,048,600; Figure 2G; Table 1A). Following gating and sorting for duplex dPCR, 78.2% (68/87) contained detectable cccDNA alone and 6.9% (6/87) were dual-positive, resulting in a total cccDNA-positive rate of 85.1% (74/87; Table 1E; Supplemental Table 8). The difference in cccDNA detection relative to the higher-FSC group (mice 512 and 514) remained highly significant (*p* = 0.0002; Table 1F).

### Heterogeneous cccDNA levels in HBsAg-positive cells isolated from in vitro infections

Next, we investigated intracellular cccDNA and HBsAg levels in cells with lower and higher FSC to understand which subpopulations may support greater cccDNA turnover. We first performed two *in vitro* infection experiments, one using cryopreserved and the other freshly plated primary human hepatocytes. HBV infection and replication efficiency were comparable between both experiments, as demonstrated by HBV DNA and HBsAg kinetics in the culture medium (Supp Figure 4A–B). Infected cells were stained with FITC-anti-HBs antibody before bulk sorting on days 9 and 12 PI (experiment 1) and days 2, 6, 12, and 13 PI (experiment 2).

**Figure 4.**
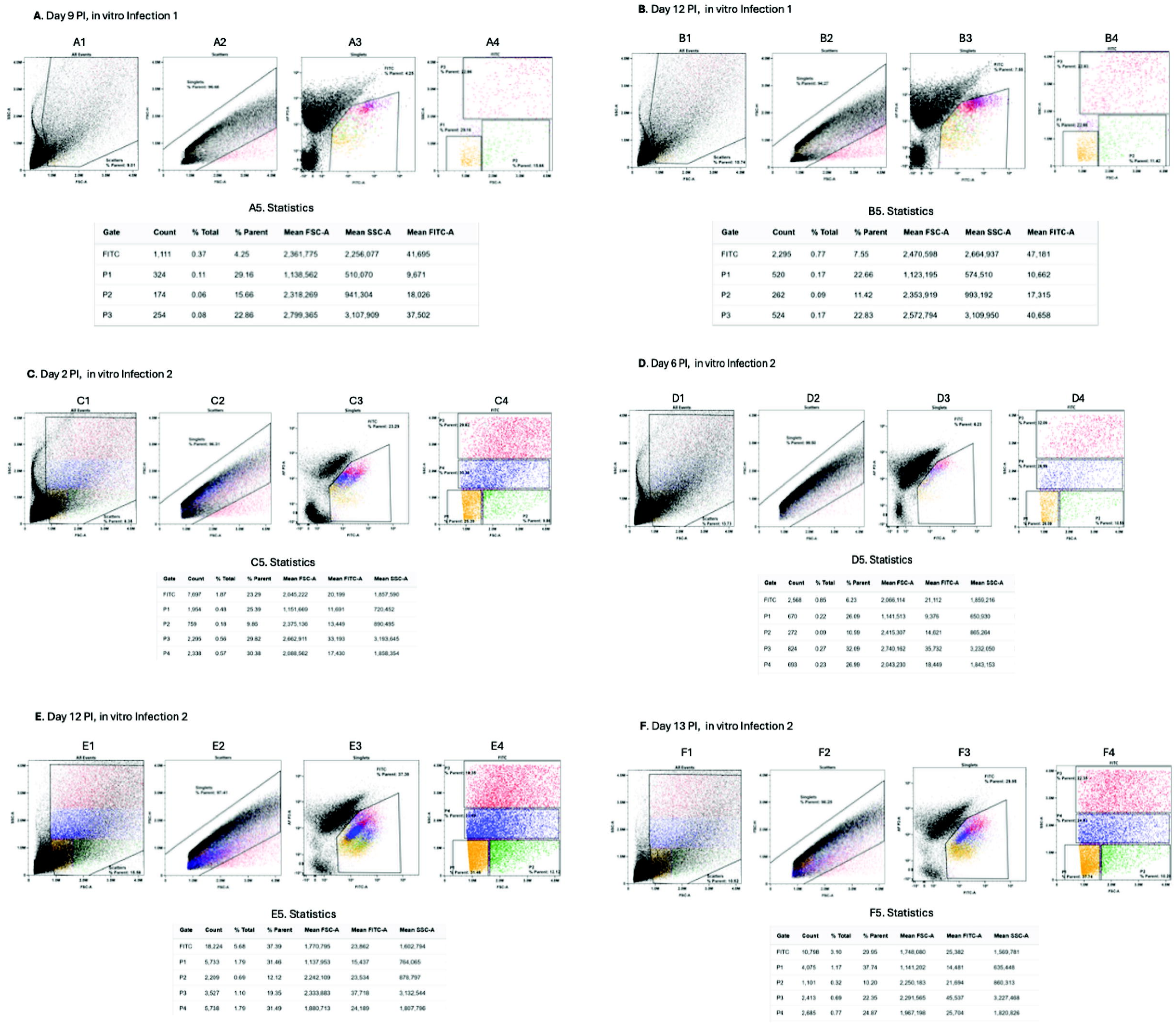
Gating and sorting HBsAg-positive cells from two in *vitro* infections. **A-B** represent cells isolated on days 9 and 12 post-infection (PI) from experiment 1. **C**–**F** represent cells isolated on days 2, 6, 12, and 13 PI from experiment 2. Each FACS panel includes: (1) total acquisition events; (2) singlet gated under FSC-A vs FSC-H; (3) HBsAg positive singlet cells gated under FITC-A vs autofluorescence P2; (4). distribution of HBsAg+ cells on FSC-A/SSC-A plots, sub-gated into populations P1–P3 (**A**–**B**) or P1–P4 (**C**–**F**); and (5) statistics.

### HBsAg-positive cells were broadly distributed on FSC and SSC plots

Singlet HBsAg-positive cells displayed a broad distribution across FSC-A and SSC-A plots. To assess whether cccDNA levels differ across scatter profiles, HBsAg-positive cells were sub-gated into P1, P2, and P3 populations for sorting in experiment 1 (Figure 4A4, B4) and into P1, P2, P3, and P4 populations in experiment 2 (Figure 4C4–F4). Geometric mean FSC-A, SSC-A, and FITC values are presented in Figure 4A5–F5.

### Average cccDNA levels in most HBsAg-positive populations were <1 copy/cell (Figure 5)

Because cells were sorted strictly from gated singlet HBsAg-positive hepatocytes, each cell is theoretically expected to contain at least one copy of cccDNA. In experiment 1, average cccDNA levels in P1 were 1.00 and 0.93 copies/cell on days 9 and 12 PI, respectively. However, average cccDNA levels in all remaining populations across all time points were markedly below 1 copy/cell, ranging from 0.002 to 0.55 copies/cell. For example, average cccDNA levels in P1 and P2 populations on day 2 PI in experiment 2 were 0.12 and 0.05 copies/cell, respectively (Figure 5A1 and B1) implying that only 1 in 10 to 20 HBsAg-positive cells retained detectable cccDNA at that time, indicative of imbalanced cccDNA turnover.

**Figure 5.**
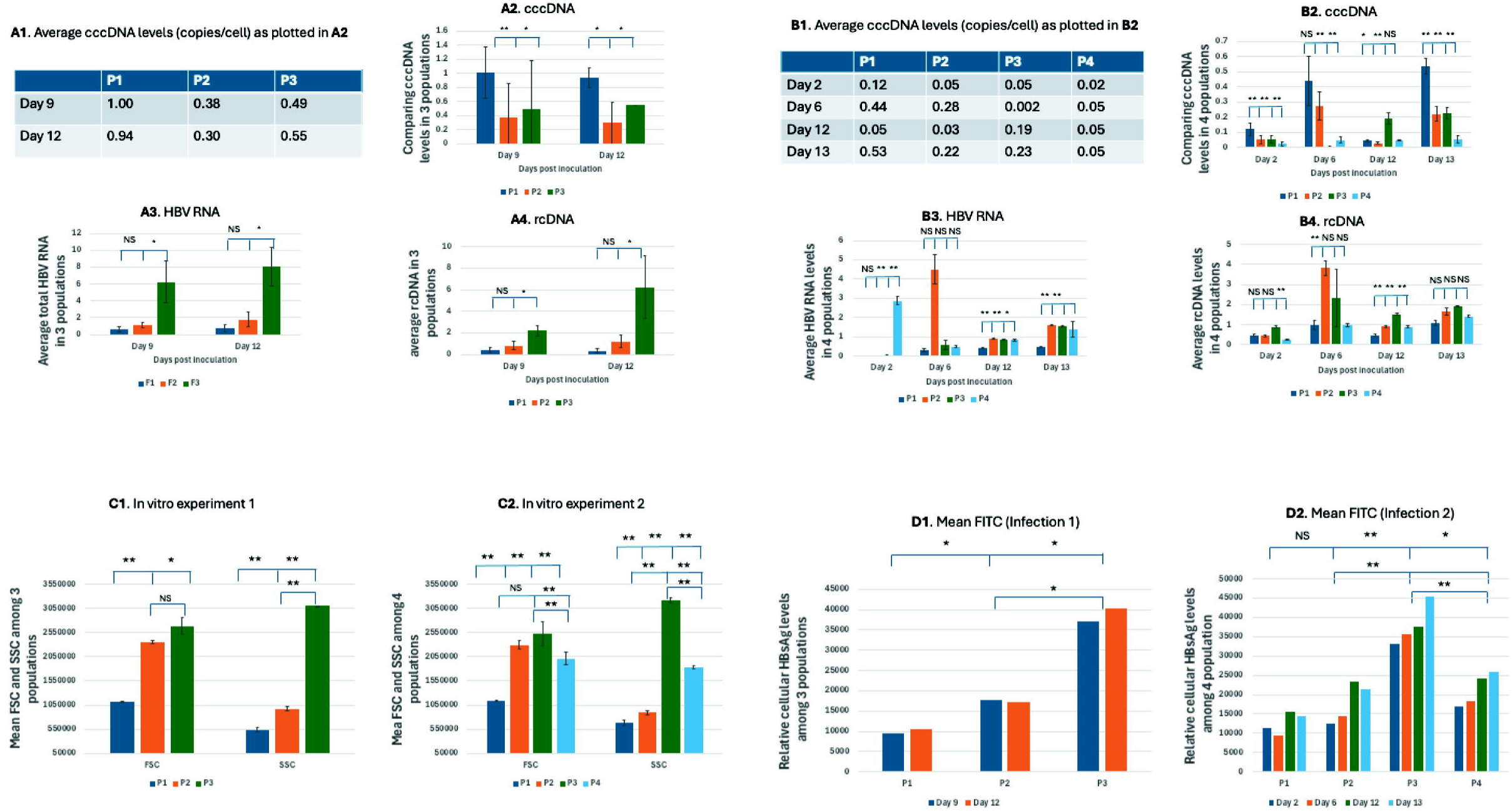
Mean cccDNA, rcDNA, HBV RNA, FSC, SSC, and FITC values among sorted HBsAg populations. **A** and **B** present viral markers analysis for *in vitro* experiment 1 and 2, respectively, A1 and B1: average cccDNA levels among different populations of HBsAg-positive cells; A2-4 and B2-4: comparing average intracellular cccDNA, HBV RNA, and rcDNA levels. **C**. Mean FSC and SSC values of HBsAg-positive cells from days 9 and 12 PI of *in vitro* infection 1 (C1) and mean FSC and SSC values of HBsAg-positive cells from days 2, 6. 12, and 13 cells from *in vitro* infection 2 (C2). **D**. Mean cellular HBsAg levels measured by mean FITC-fluorescence intensity for populations P1–P3 of HBsAg-positive cells (experiment 1, D1) and P1–P4 of HBsAg-positive cells (experiment 2, D2). Data are expressed as mean ± SD. Statistical significance between sub-populations was determined using Student’s t-test. \**P* < 0.05; \*\**P* < 0.01; and NS: not significant.

### Lower cccDNA levels in HBsAg-positive cells with higher FSC and SSC

Mean FSC and SSC values in P2 were significantly higher than in P1 (Figure 5C), and P1 and P2 FSC values were comparable to the lower- and higher-FSC hepatocyte populations isolated from chimeric mice (Figure 2). Significantly higher cccDNA levels were detected in P1 compared with P2 on days 9 and 12 PI (experiment 1, Figure 5A2) and on days 2, 12, and 13 PI (experiment 2), with numerically higher levels on day 6 PI (experiment 2; Figure 5B2). Average cccDNA levels in P1 were also significantly higher than in P3 across both experiments and significantly or numerically higher than in P4 in experiment 2 (Figure 5A2, B2). These findings suggest that cccDNA in HBsAg-positive cells with higher FSC may be prone to greater imbalanced turnover.

### HBsAg-positive cells with higher FSC and SSC harbored higher HBsAg levels

Relative intracellular HBsAg levels (measured by mean FITC intensity) increased alongside higher FSC and SSC values (Figure 5C, D). The highest FITC intensities were detected in P3 populations, which exhibited the highest SSC values (Figure 5C) and higher HBV RNA and rcDNA levels in experiment 1 (Figure 5A3–A4) and on days 12 and 13 PI in experiment 2 (Figure 5B3, B4). Mean FITC intensity in P2–P3 (experiment 1) and P2–P4 (experiment 2) was significantly or numerically higher than in P1, and FITC intensity in P3-P4 increased over time (Figure 5D2). The proportional relationship between FITC and FSC/SSC indicates that cells with higher FSC and SSC harbor higher intracellular HBsAg levels, whereas lower-FSC/SSC cells harbor lower levels. Thus, significantly lower cccDNA levels may reflect greater imbalanced cccDNA turnover in HBsAg-high than in HBsAg-low cells.

### Average cccDNA levels <1 copy/cell in HBsAg-positive and double positive cells from perfused livers on day 110 PI

To further investigate cccDNA levels in HBsAg-positive cells *in vivo*, we perfused three livers from an independent animal experiment designed to evaluate the therapeutic impact of HBVZ10 combined with entecavir. HBVZ10 is an investigational HBV therapy engineered to expand endogenous anti-HBs antibody production by converting skeletal muscle cells into sustained antibody-producing factories. A single dose achieves anti-HBs levels ≥100,000 mIU/mL sustained for at least 200 days ^16,17^, thereby blocking *de novo* infection-mediated cccDNA replenishment. Three HBV-infected uPA/SCID mice were perfused on day 110 PI, i.e. after peak infection. Mouse M03 was mock treated; mouse M013 received entecavir monotherapy from day 48 to day 110 PI; and mouse M018 received a single dose (2.5×10^10^ vg) of HBVZ10 on day 42 PI followed by the same entecavir regimen as M013. Serum HBV DNA and HBsAg kinetics are shown in Figure 6A and B.

**Figure 6.**
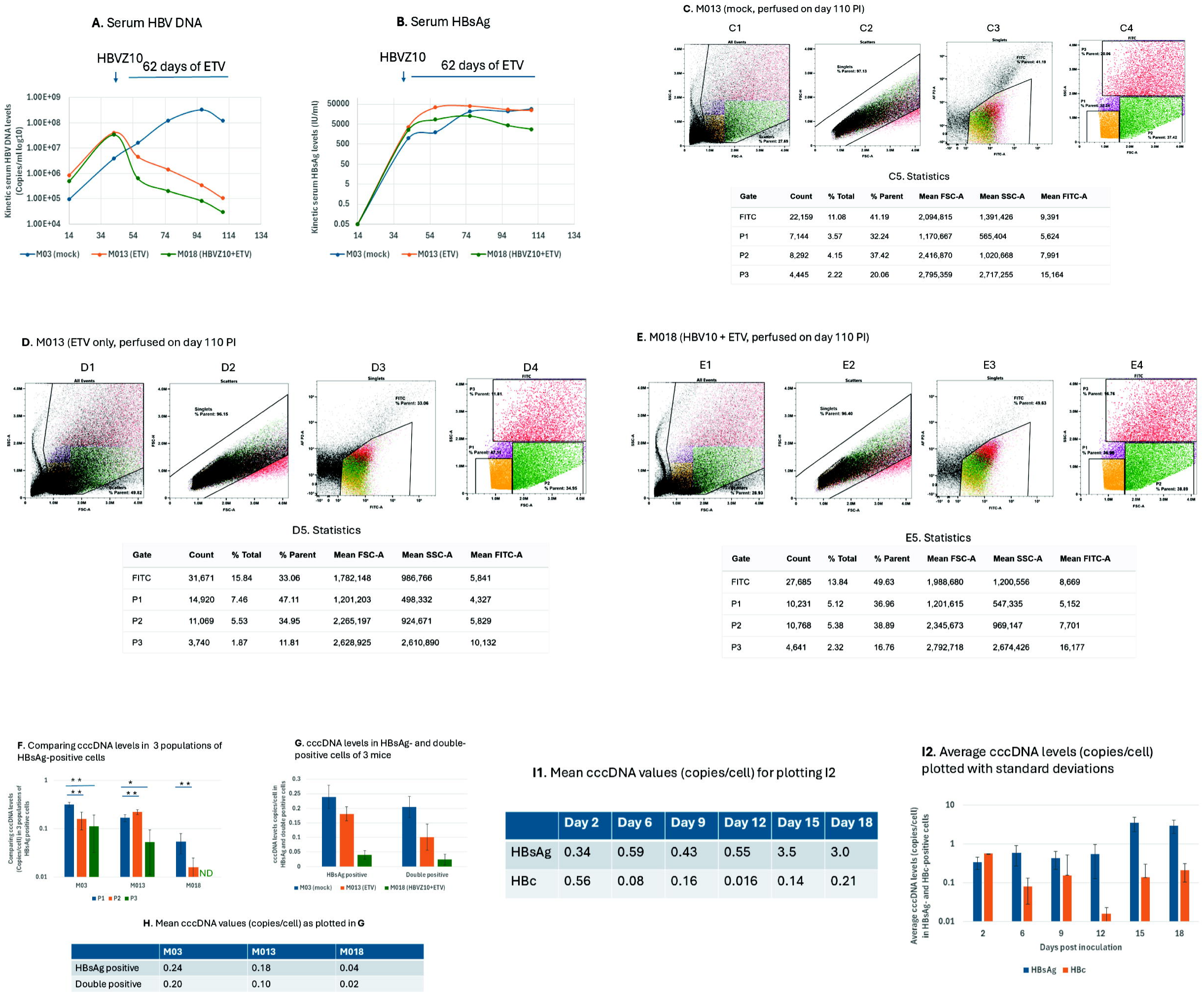
HBV markers and cytometric analysis of HBV infected cells from 3 perfused livers and *in vitro* infection 3. **A**-**B**. Kinetic serum HBV DNA (copies/ml log10, A) and HBsAg levels (IU/ml, B) of 3 perfused livers. **C**-**E**. Flow cytometric analysis of HBsAg-positive cells isolated from 3 perfused livers of mice M03, M013, and M018 on days 110 PI, respectively. Each FACS panel includes: (1) total acquisition events; (2) singlet gated under FSC-A vs FSC-H; (3) HBsAg positive singlet cells gated under FITC-A vs autofluorescence P2; (4). distribution of HBsAg+ cells on FSC-A/SSC-A plots, sub-gated into populations P1–P3; and (5) statistics. **F**. Comparison of average cccDNA levels among 3 HBsAg positive populations isolated from 3 perfused livers. **G**. Comparison of average cccDNA levels in HBsAg-positive and double-positive cells from the three perfused livers. **H**. Average cccDNA levels (copies/cell) used for plotting G. **I**. Average cccDNA levels (I1 in table and I2 in bars) in HBsAg-positive and HBc-positive cells at days 2, 6, 9, 12, 15, and 18 PI of *in vitro* experiment 3. Average cccDNA levels in F are expressed as mean ± SD. Statistical significance between sub-populations (P1–P3) was determined using Student’s t-test. *P < 0.05; **P < 0.01. ND: not detected.

Single cells from each perfused liver were double-stained with FITC-anti-HBs and Alexa Fluor 647 (AF647)-anti-HBc antibody and analyzed using the same flow cytometer and gating strategy applied in *in vitro* experiment 1 (Figure 6C–E). HBsAg-positive cells again displayed a broad distribution across FSC-A and SSC-A plots and were sorted into P1, P2, and P3 populations (Figure 6C4, D4, E4). Consistent with the *in vitro* infections, mean FSC-A, SSC-A, and FITC values increased progressively from P1 to P2 to P3 (Figure 6C5, D5, E5), confirming comparable scatter and antigen profiles *in vitro* and *in vivo*.

cccDNA levels across the three HBsAg-positive populations were below 1 copy/cell by ABQ dPCR. Average cccDNA levels in P1 were significantly higher than in P2 for mice M03 and M018, and higher than in P3 across all three mice (Figure 6F), aligning with the two *in vitro* infections. In mouse M013, however, average cccDNA levels in P1 were significantly lower than in P2, though still higher than in P3. Overall, these *in vivo* findings support that significantly lower cccDNA levels, reflecting greater imbalanced turnover, occur more frequently, though not exclusively, in HBsAg-positive cells with higher HBsAg levels and higher FSC values.

We also observed a progressive decline in average cccDNA levels across HBsAg-positive cells from the three perfused livers: 0.24 copies/cell in M03 (mock-treated), a modest reduction to 0.18 copies/cell in M013 (entecavir monotherapy, blocking one replenishment pathway), and a 6-fold reduction to 0.04 copies/cell in M018 (HBVZ10 plus entecavir, blocking both pathways; Figure 6G, H). The magnitude of reduction scaled with the extent of replenishment blockade, underscoring ongoing cccDNA loss underneath the observed cccDNA reduction and the contribution of replenishment to maintaining baseline cccDNA levels in infected cells.

Similarly, average cccDNA levels in double-positive cells were <1 copy/cell at 0.20, 0.10, and 0.02 copies/cell in mice M03, M013, and M018, respectively (Figure 6G, H), indicating imbalanced cccDNA turnover in double-positive cells.

Additionally, we verified whether HBsAg FITC mean values (MFI) reliably reflects intracellular HBsAg abundance. We sorted 809 P1 and 706 P2 HBsAg-positive cells from mouse M03, yielding total MFIs of 44,791 and 55,377, respectively, and resulting in P2/P1 MFI ratio of 1.42 after normalized with the numbers of sorted cells, or ∼42% higher HBsAg in P2. Subsequent lysis and HBsAg ELISA of these two sorted populations yielded a P2/P1 optical density (OD) signal ratio of 1.35, or ∼35% higher HBsAg in P2, confirming both the direction and approximate magnitude of higher HBsAg levels in P2 cells.

### Imbalanced cccDNA turnover detected in most HBsAg-positive and HBc-positive cells

We performed a third *in vitro* infection experiment using fresh primary human hepatocytes (PXB cells; PhoenixBio). Infected cells were harvested on days 2, 6, 9, 12, 15, and 18 PI, and HBV DNA and HBsAg kinetics in the culture medium are shown in Supp Figure 5A and B.

Harvested cells were double-stained with FITC-conjugated anti-HBs and AF647-conjugated anti-HBc antibodies, and HBsAg-positive and HBc-positive populations were bulk-sorted for cccDNA quantification using the same dPCR assay. Average cccDNA levels in HBsAg-positive cells ranged from 0.34 to 0.59 copies/cell on days 2, 6, 9, and 12 PI, but reached 3.5 and 3.0 copies/cell on days 15 and 18 PI (Figure 6I), respectively. Whether these levels on days 15 and 18 PI reflect minimal cccDNA loss or balanced cccDNA turnover remains to be determined. Average cccDNA levels in HBc-positive cells remained <1 copy/cell across all six time points, ranging from 0.016 to 0.56 copies/cell (Figure 6I), indicating that imbalanced cccDNA turnover also occurs in HBc-positive cells, and it is not merely a cross-sectional snapshot but recurs repeatedly over time. Together, these findings further support that imbalanced cccDNA turnover occurs in most infected cells and confirm that our dPCR assay readily detects higher cccDNA copy numbers when present.

## Discussion

In this study, significantly lower cccDNA levels were more frequently detected in HBsAg-positive cells with higher HBsAg levels than in cells with lower HBsAg levels. Average cccDNA levels in most infected populations were well below 1 copy/cell across both *in vitro* and *in vivo* infections, indicating imbalanced cccDNA turnover.

In the uPA/SCID chimeric mouse model, infection peaks around weeks 11–12 PI ^19,21^. Upon reaching the peak, most susceptible hepatocytes have been infected. Under the assumption that cccDNA remains stable in infected cells ^2^, most hepatocytes would be expected to harbor detectable cccDNA after peak infection. Unexpectedly, single-cell duplex dPCR revealed that cccDNA detectability was associated with cell FSC values. Subsequent HBsAg staining showed that lower- and higher-FSC cells corresponded to lower and higher intracellular HBsAg levels, respectively. Our findings suggest that HBsAg-positive cells with higher HBsAg levels may more often, though not exclusively, undergo greater imbalanced cccDNA turnover, resulting in significantly lower cccDNA levels than in HBsAg-low cells.

While the exact biological mechanism remains unclear, high intracellular HBsAg accumulation may trigger restriction of HBV replication to prevent cytopathic outcomes ^22^, with imbalanced cccDNA turnover serving to keep replication constrained for noncytopathic persistent infection ^19^. If confirmed, this template-level restriction would differ fundamentally from the strategies employed by HIV and HSV, which establish noncytopathic infection primarily through transcriptional silencing during the transition from the acute or lytic phase to latency ^23–26^.

Because intracellular HBsAg and rcDNA are far more abundant than cccDNA, they likely take longer to clear after cccDNA loss, and may result in cccDNA⁻/HBsAg⁺ or cccDNA⁻/HBsAg+ and rcDNA⁺ phenotypes.

Except for 3 of 13 time points analyzed, average cccDNA levels across most HBsAg-positive populations and HBc-positive and double-positive populations isolated from *in vitro* and *in vivo* infections were markedly below 1 copy/cell. These low levels suggest not only cccDNA loss, but also inefficient replenishment within these infected populations; if replenishment were efficient and timely, steady-state cccDNA levels would remain at ≥1 copy per infected cell, potentially masking loss. Thus, cccDNA turnover in most infected cells across both *in vivo* and *in vitro* infections appears imbalanced, with replenishment lagging behind loss.

The suggested cccDNA loss across both *in vivo* and *in vitro* infections is consistent with clinical findings showing that varying durations of nucleos(t)ide analogue (NA) therapy reduce intrahepatic cccDNA levels by 1 to 2.9 log₁₀ ^8–13^. Thus, the observed cccDNA reduction reflects the combined effect of ongoing cccDNA loss and NA-mediated blockade of cccDNA replenishment.

Average cccDNA levels in the three *in vitro* infection experiments and three perfused livers were calculated from bulk-sorted cells, which is more robust than single-cell assays because it permits 2 to 12 retests per sample. Direct counting of sorted cells on the flow cytometer is also more objective and accurate than estimating cell numbers from tissue weight or housekeeping gene copy numbers^8,19^. Our ABQ dPCR instrument is annually calibrated and capable of single-copy detection. Analysis of positive controls (∼30 copies) across 24 independent assays demonstrated a bell-shaped distribution (data not shown), indicating random rather than systematic variation; one standard deviation was ∼25% of the mean (two SDs = 50%). Such variation cannot account for the >1,000-fold differences (3.5 to 0.002 copies/cell) observed across HBsAg-positive populations. Instead, these wide disparities likely reflect substantial heterogeneity in the efficiency of cccDNA replenishment across individual cells that may differ in replication stage or/and extracellular virion density that surround infected hepatocytes or other unknown factors. Moreover, our assay detected 1.00 copy/cell in P1 on day 9 PI (*in vitro* experiment 1) and 3.5 and 3.0 copies/cell on days 15 and 18 PI (*in vitro* experiment 3), confirming that low cccDNA levels are unlikely to result from assay or instrument artifacts.

Our findings align with average cccDNA levels reported in patients with chronic HBV infection. For instance, liver biopsies from 24 HBeAg-positive patients showed an average of 93,325 cccDNA copies per million cells (0.09 copies/cell) ^27^. Even assuming that only one-third of liver cells remained infected, this yields 0.30 copies/cell, meaning that, on average, only 1 in 3 or 4 infected cells contains detectable cccDNA in HBeAg-positive livers. Thus, imbalanced cccDNA turnover may also occur in HBV-infected native human livers, lowering cccDNA levels below 1 copy/cell.

Elucidating cccDNA dynamics in infected cells remains a formidable challenge, and this study represents an initial step toward establishing that imbalanced cccDNA turnover occurs in most infected cells. Our findings may prompt future studies to define the cellular and virological mechanisms that impede efficient cccDNA replenishment. Notably, our operational definition of imbalanced turnover may underestimate its true frequency: under a Poisson distribution, a population averaging 1 copy/cell can still contain cells with >1 copy/cell alongside cells lacking cccDNA altogether. Ideally, imbalanced cccDNA turnover should be further evaluated by isolating HBsAg-positive, HBc-positive, and double-positive hepatocytes from HBV-infected native human livers. Finally, although HBV DNA integration occurs during both *in vivo* and *in vitro* infections, it is a rare event (approximately 1 in 1,000 to 10,000 infected cells) ^28,29^. While we cannot exclude the possibility that HBsAg expression in a small subset of sorted cells was driven by integrated HBV DNA, such a low frequency is unlikely to alter our main conclusions, particularly because average cccDNA levels in HBsAg-positive cells mirrored those in HBc-positive and double-positive populations.

In conclusion, contrary to the expectation of at least one copy of cccDNA per infected cell, average cccDNA levels across most infected populations in both *in vivo* and *in vitro* infections were markedly below 1 copy/cell. This finding suggests that cccDNA turnover is frequently imbalanced, with replenishment too inefficient to restore even a single copy per cell after loss, thereby lowering the intracellular cccDNA burden. Together, inefficient replenishment and a low cccDNA burden represent both a vulnerability of HBV persistence and an opportunity to clear cccDNA, warranting therapeutic exploration to achieve an HBV cure through cccDNA elimination.

## Acknowledgements

This work was supported in part by the Assistant Secretary of Defense for Health Affairs, endorsed by the Department of Defense, through the Peer Reviewed Medical Research Program under Award Number HT9425-23-1-0121. The *in vitro* infections and the second *in vivo* infection were supported by NIH research contract 75N93025C00023. We thank Mr. Roger Ptak and Drs. Brigitte Sanders and Joshua Radke (NIAID, NIH) for participation and support. Opinions, interpretations, conclusions, and recommendations are those of the authors and are not necessarily endorsed by the Department of War or the NIH. The authors thank the Flow Cytometry Shared Resource of the University of Maryland Marlene and Stewart Greenebaum Comprehensive Cancer Center for flow cytometry analysis and cell sorting, supported by the Maryland Department of Health’s Cigarette Restitution Fund Program (CH-649-CRF) and the National Cancer Institute Cancer Center Support Grant (P30CA134274).

## Author Contributions

**Conceptualization: YYZ**

**Methodology: YYZ, XF, YC, and YW**

**Investigation: BHZ, YZ, YC, CML, NA, and XF**

**Formal analysis: YYZ, XF, and YW**

**Project administration: YC and SH**

**Supervision: YYZ and YC**

**Funding Acquisition: YYZ**

**Visualization: YYZ, XF, and NA**

**Writing: YYZ**

**Review/Editing: YYZ, JH, XF, and FZ**

## Funding

This study was supported by the Peer Reviewed Medical Research Program (PRMRP) of Congressionally Directed Medical Research Programs (CDMRP), under Award Number HT9425-23-1-0121, and by NIH research contract 75N93025C00023. Opinions, interpretations, conclusions, and recommendations are those of the authors and are not necessarily endorsed by the CDMRP or the NIH.

## Conflict of Interest

YYZ and BHZ are employees of HBVtech.

---

**Table 1A.** Geometric means of FSC-A and SSC-A values of gated dense population for each mouse.

| Mouse ID | FSC Gain Setting Voltage (V)# | Mean FSC-A values* | Mean SSC-A values* |
|---|---|---|---|
| Lower FSC Group |  |  |  |
| 502 | 100 | 1247057 | 573300 |
| 509 | 100 | 1217327 | 509529 |
| 503 | 120 | 1045810 | 507108 |
| 504 | 121 | 1296590 | 671889 |
| 510 | 121 | 1205305 | 638924 |
| 518 | 117 | 1268371 | 680467 |
| Means per group |  | 1213410 | 596870 |
| Higher FSC Group |  |  |  |
| 512 | 114 | 1576001 | 799955 |
| 514 | 114 | 1577950 | 662430 |
| Mean per group |  | 1576976 | 731193 |

\# Automated daily QC adjusts gain/voltage to keep calibration beads constant, and the direct comparison is valid despite the differences in voltage between week 11 and other weeks. \* Geometric means.

**Table 1B.** Summary of duplex dPCR results from 5 mice (weeks 11, 19, and 23 PI)

| cccDNA only (n, %, 95% CI) | rcDNA only (n, %, 95% CI) | Dual positivity (n, %, 95% CI) | Total (n, %) |
|---|---|---|---|
| 306 (86%, 83.0-90%) | 28 (8%, 5-11%) | 21 (6%, 3-8%) | 355 (100%) |

**Table 1C.**
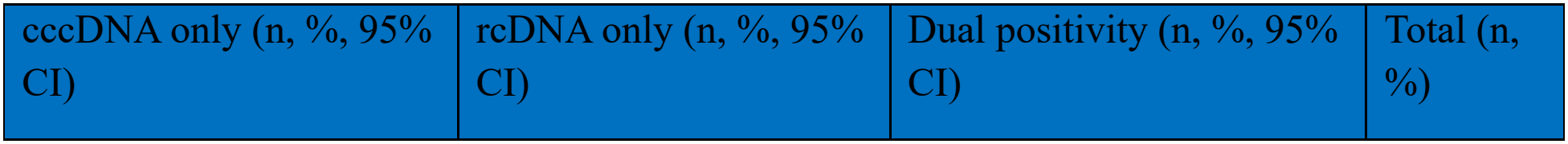
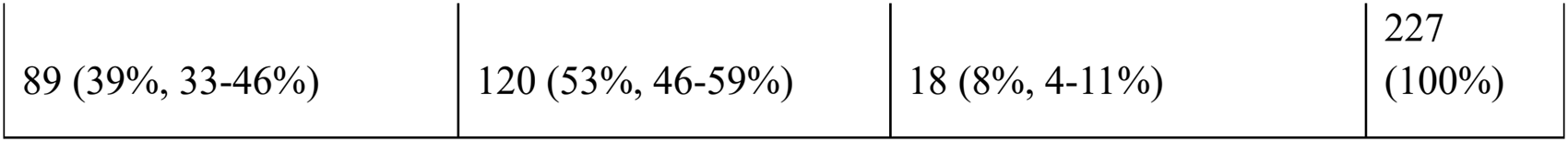
Summary of duplex dPCR results from mice 512 and 514 (week 32 PI)

| cccDNA only (n, %, 95% CI) | rcDNA only (n, %, 95% CI) | Dual positivity (n, %, 95% CI) | Total (n, %) |
|---|---|---|---|
| 89 (39%, 33-46%) | 120 (53%, 46-59%) | 18 (8%, 4-11%) | 227 (100%) |

**Table 1D.** Comparison of percentages of cells with detectable cccDNA.

|  | cccDNA+ | cccDNA- | Total Cells | Odds Ratio, (95% CI) |
|---|---|---|---|---|
| Cells with lower FSC from 5 mice | 327* | 28 | 355 | 0.077 (0.026 - 0.231) |
| Cells with higher FSC from mice 512 and 514 | 107* | 120 | 227 |  |

\**P*<0.0001 by a mixed-effects logistic regression model with a random effect.

**Table 1E.** Summary of duplex dPCR results from mice 516 and 518.

| cccDNA only (n, %, 95% CI) | rcDNA only (n, %, 95% CI) | Dual positivity (n, %, 95% CI) | Total (n, %) |
|---|---|---|---|
| 68 (78.2%, 69.5-86.8%) | 13 (14.9%, 7.5-22.4%) | 6 (6.9%, 1.6-12.2%) | 87 (100%) |

**Table 1F.** Comparison of percentages of cells with detectable cccDNA.

|  | cccDNA+ | cccDNA- | Total | Odds Ratio (95% CI) |
|---|---|---|---|---|
| Cells with lower FSC from mice 516 and 518 | 74* | 13 | 87 | 0.162 (0.063 - 0.42) |
| Cells with higher FSC from mice 512 and 514 | 107* | 120 | 227 |  |

\**p*=0.0002 by a mixed-effects logistic regression model with a random effect. With an overall α = 0.05 across two independent primary comparisons, the Bonferroni-adjusted significance threshold was α = 0.025; both p-values in Tables 1D and 1F remained well below 0.025.

## Notes

### Competing Interest Statement

The authors have declared no competing interest.

