## Supplementary material for "Imbalanced cccDNA Turnover and Reduced cccDNA Burden in Most Infected Cells Across *In Vivo* and *In Vitro* HBV Infections": Supp Figure 1-3


Bai-Hua Zhang et al


### Supp Figure 1

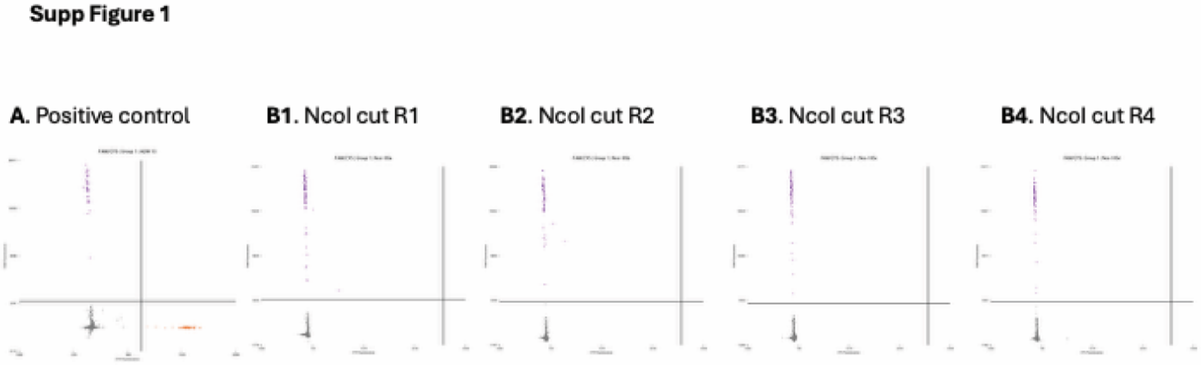


**C.** Detection statistics

| | Positive control | Nco I 85a | Nco I 85b | Nco I 85c | Nco I 85d |
| --- | --- | --- | --- | --- | --- |
| All Neg | 20289 | 20388 | 20402 | 20381 | 20393 |
| FAM | 47 | 86 | 72 | 93 | 79 |
| CY5 | 68 | 0 | 0 | 0 | 0 |
| FAM CY5 | 0 | 0 | 0 | 0 | 0 |
| | 20404 | 20474 | 20474 | 20474 | 20472 |

**Supplemental Figure 1. Specificity of duplex dPCR: Exclusion of linearized HBV monomer plasmid from rcDNA detection.** Duplex dPCR master mix included cccDNA-specific primers with a FAM-labeled probe and rcDNA-specific primers with a Cy5-labeled probe. **(A)** Positive control containing approximately 40 copies of HBV DNA plasmid and additional 40 copies of rcDNA isolated from an infected humanized mouse liver; both molecular targets were successfully detected. **(B1–B4)** Target specificity evaluation across four technical replicates of approximately 85 copies of NcoI-linearized HBV monomer plasmid. While cccDNA signals were robustly detected, no false-positive rcDNA signals were generated in the same reactions. **(C)** Digital PCR detection statistics report generated by the QuantStudio Absolute Q (ABQ) dPCR software (v6.4).

### Supp Figure 2

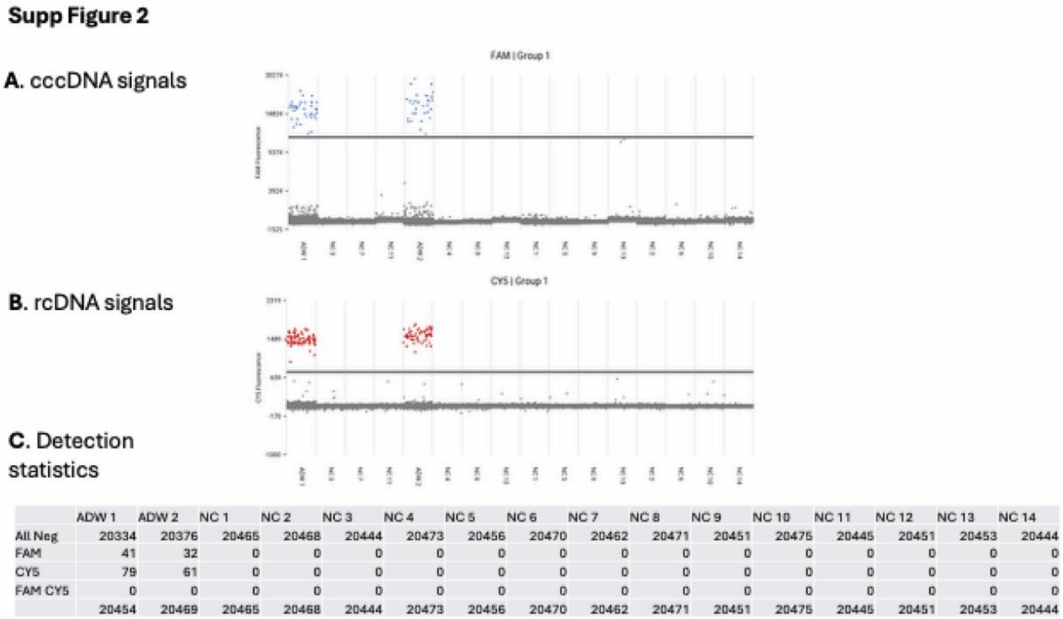


| | ADW 1 | ADW 2 | NC 1 | NC 2 | NC 3 | NC 4 | NC 5 | NC 6 | NC 7 | NC 8 | NC 9 | NC 10 | NC 11 | NC 12 | NC 13 | NC 14 |
|---|---|---|---|---|---|---|---|---|---|---|---|---|---|---|---|---|
| All Neg | 20334 | 20376 | 20465 | 20468 | 20444 | 20473 | 20456 | 20470 | 20462 | 20471 | 20451 | 20475 | 20445 | 20451 | 20453 | 20444 |
| FAM | 41 | 32 | 0 | 0 | 0 | 0 | 0 | 0 | 0 | 0 | 0 | 0 | 0 | 0 | 0 | 0 |
| CY5 | 79 | 61 | 0 | 0 | 0 | 0 | 0 | 0 | 0 | 0 | 0 | 0 | 0 | 0 | 0 | 0 |
| FAM CY5 | 0 | 0 | 0 | 0 | 0 | 0 | 0 | 0 | 0 | 0 | 0 | 0 | 0 | 0 | 0 | 0 |
| | 20454 | 20469 | 20465 | 20468 | 20444 | 20473 | 20456 | 20470 | 20462 | 20471 | 20451 | 20475 | 20445 | 20451 | 20453 | 20444 |

**Supplemental Figure 2. Evaluation of duplex dPCR background signal across negative controls.** Duplex dPCR master mix included cccDNA-specific primers with a FAM-labeled probe and rcDNA-specific primers with a Cy5-labeled probe. Two positive controls (ADW1 and ADW2) each contained approximately 40 copies of HBV DNA plasmid and 40 copies of rcDNA isolated from an infected humanized mouse liver. **(A)** FAM channel analysis, demonstrating that cccDNA signals were exclusively detected in the positive controls (ADW1 and ADW2) and absent in all 14 replicates of negative controls containing uninfected human hepatocyte matrices. **(B)** Cy5 channel analysis, demonstrating that rcDNA signals were exclusively detected in the positive controls (ADW1 and ADW2) and absent across all 14 negative control replicates. **(C)** Digital PCR detection statistics report generated by the QuantStudio Absolute Q (ABQ) dPCR software (v6.4).

### Supp Figure 3

**Supp Figure 3**

**A.** cccDNA copies for each replicate

**B.** rcDNA copies for each replicate

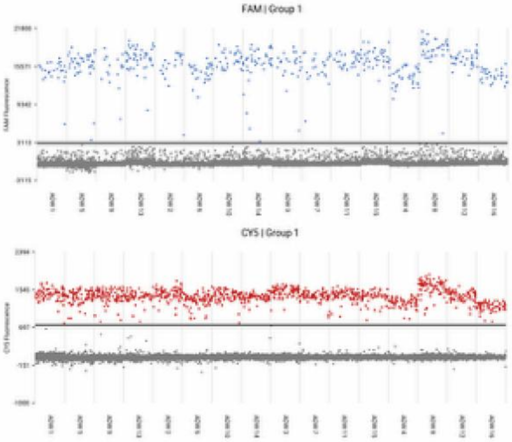


**C.** Detection statistics

| | ADW 1 | ADW 2 | ADW 3 | ADW 4 | ADW 5 | ADW 6 | ADW 7 | ADW 8 | ADW 9 | ADW 10 | ADW 11 | ADW 12 | ADW 13 | ADW 14 | ADW 15 | ADW 16 | Mean | STDEV |
|---|---|---|---|---|---|---|---|---|---|---|---|---|---|---|---|---|---|---|
| All Neg | 20372 | 20381 | 20364 | 20364 | 20360 | 20359 | 20371 | 20336 | 20375 | 20366 | 20380 | 20358 | 20289 | 20322 | 20348 | 20355 | | |
| FAM | 25 | 20 | 23 | 32 | 35 | 28 | 23 | 36 | 17 | 30 | 26 | 33 | 47 | 38 | 38 | 30 | 30 | 8 |
| CY5 | 70 | 71 | 80 | 63 | 80 | 85 | 69 | 78 | 82 | 75 | 70 | 68 | 68 | 71 | 55 | 63 | 72 | 8 |
| FAM CY5 | 0 | 0 | 0 | 0 | 1 | 0 | 0 | 0 | 0 | 0 | 0 | 0 | 0 | 1 | 0 | 0 | | |
| | 20467 | 20472 | 20467 | 20459 | 20476 | 20472 | 20463 | 20450 | 20474 | 20471 | 20476 | 20459 | 20404 | 20432 | 20441 | 20448 | | |

**Supplemental Figure 3. Intra-assay variation and reproducibility of the duplex dPCR.** The intra-assay reproducibility was evaluated using 14 replicates of a positive control mixture containing approximately 30 copies of HBV DNA plasmid and 40 copies of rcDNA. **(A)** Quantification of cccDNA signals across the14 replicates. **(B)** Quantification of rcDNA signals across the14 replicates. **(C)** Detection statistics summary. The mean copy number and standard deviation (SD) were 30.0 ±7.8 for cccDNA and 71.8 ±7.9 for rcDNA.

**Supp Figure 4**

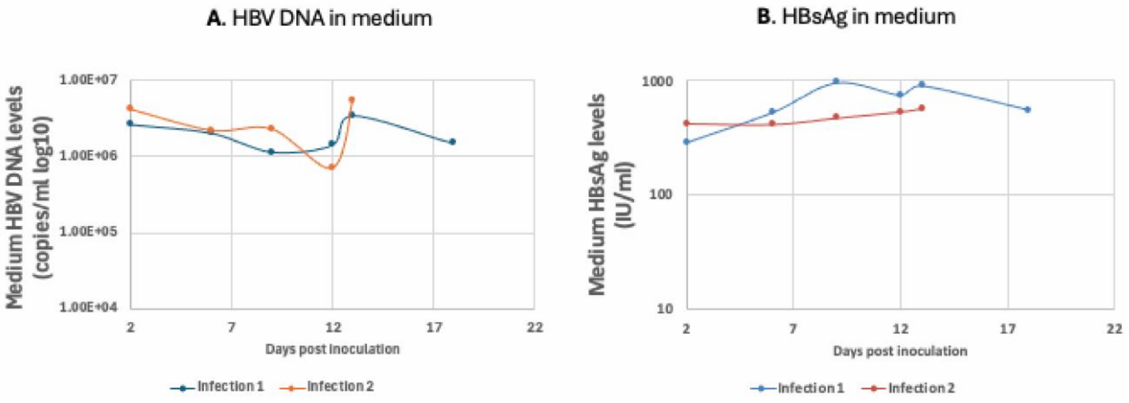



**Supplemental Figure 4. Kinetic HBV DNA levels (copies/ml log10, A) and HBsAg levels (IU/ml, B) in medium for *in vitro* infection 1 and 2.**

**Supp Figure 5**

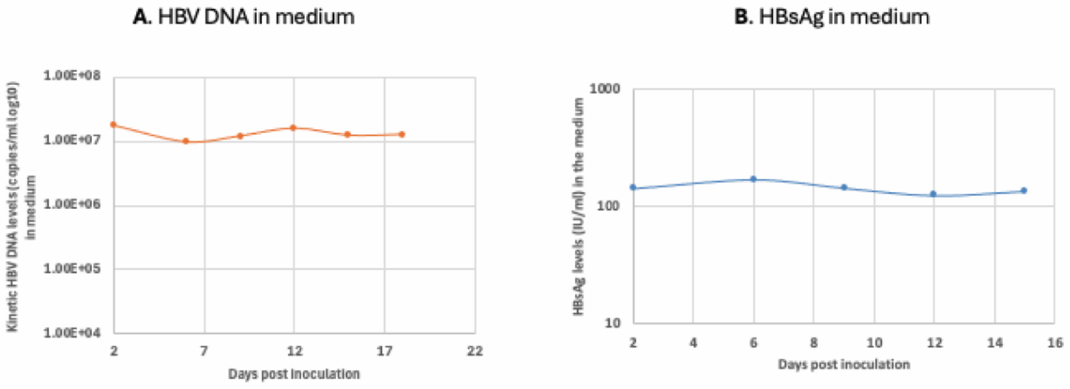

**Supplemental Figure 5. Kinetic HBV DNA levels (copies/ml log10, A) and HBsAg levels (IU/ml, B) in medium for *in vitro* infection 3.**

**Supp Table 1. Summary of the duplex dPCR results for mouse 502 untreated perfused in week 11PI**

| Mouse 502 | | | | |
| --- | --- | --- | --- | --- |
| Plate | cccDNA only | rcDNA only | Dual positivity | Total |
| P3 | 18 (85%) | 2 (10%) | 1 (5%) | 21 |
| P4 | 22 (96%) | 0 (0%) | 1 (4%) | 23 |
| Subtotal | 40 (91%) | 2 (5%) | 2 (5%) | 44 |

**Supp Table 2. Summary of the results for mouse 509 treated perfused in week 11 PI**

| Mouse 509 | | | | |
| --- | --- | --- | --- | --- |
| Plate | cccDNA only | rcDNA only | Dual positivity | Total |
| P2 | 20 (69%) | 6 (21%) | 3 (10%) | 29 |
| P9 | 19 (90%) | 2 (10%) | 0 | 21 |
| Total | 39 (78%) | 8 (16%) | 3 (6%) | 50 |

**Supp Table 3. Summary of the duplex dPCR results from mouse 503 untreated perfused on week 23 PI**

| Mouse 503 | | | | |
| --- | --- | --- | --- | --- |
| Plate | cccDNA only | rcDNA only | Dual positivity | Total |
| P3 | 32 (82%) | 7 (18%) | 0 | 39 |
| P6 | 33 (85%) | 4 (10%) | 2 (5%) | 39 |
| Subtotal | 65 (83%) | 11 (14%) | 2 (3%) | 78 |

**Supp Table 4. Summary of the duplex dPCR results for mouse 504 untreated perused in week 23 PI**

| Mouse 504 | | | | |
| --- | --- | --- | --- | --- |
| Plate | cccDNA only | rcDNA only | Dual positivity | Total |
| P1 | 7 (78%) | 1 (11%) | 1 (11%) | 9 |

| | | | | |
|---|---|---|---|---|
| P3 | 27 (90%) | 3 (10%) | 0 | 30 |
| P4 | 31 (97%) | 0 | 1 (3%) | 32 |
| Subtotal | 65 (92%) | 4 (6%) | 2 (3%) | 71 |

**Supp Table 5. Summary of the duplex dPCR results from mouse 510 treated perfused in week 23 PI**

| Mouse 510 | | | | |
|---|---|---|---|---|
| Plate | cccDNA only | rcDNA only | Dual positivity | Total |
| P3 | 60 (91%) | 0 | 6 (9%) | 66 |
| P4 | 37 (80%) | 3 (7%) | 6 (13%) | 46 |
| Subtotal | 97 (87%) | 3 (3%) | 12 (11%) | 112 |

**Table 6. Summary of the results for mouse 512 treated perfused in week 32 PI**

| Mouse 512 | | | | |
|---|---|---|---|---|
| Plate | cccDNA only | rcDNA only | Dual positivity | Total |
| P2 | 2 (6%) | 30 (88%) | 2 (6%) | 34 |
| P3 | 10 (59%) | 7 (41%) | 0 | 17 |
| P4 | 9 (75%) | 1 (8%) | 2 (17%) | 12 |
| P5 | 13 (76%) | 4 (24%) | 0 (0%) | 17 |
| P6 | 16 (89%) | 2 (11%) | 0 | 18 |
| Total | 50 (51%) | 44 (45%) | 4 (4%) | 98 |

**Supp Table 7. Summary of the duplex dPCR results for mouse 514 treated perfused in week 32PI**

| Mouse 514 | | | | |
|---|---|---|---|---|
| Plate | cccDNA only | rcDNA only | Dual positivity | Total |
| P2 | 12 (41%) | 13 (45%) | 4 (14%) | 29 |
| P3 | 4 (21%) | 12 (63%) | 3 (16%) | 19 |
| P4 | 9 (31%) | 20 (69%) | 0 | 29 |
| P5 | 7 (35%) | 12 (60%) | 1 (5%) | 20 |
| P6 | 7 (22%) | 19 (59%) | 6 (19%) | 32 |
| Total | 39 (30%) | 76 (59%) | 14 (11%) | 129 |

**Supp Table 8. Summary of the duplex dPCR results from mice 516 and 518 untreated perfused in week 34 PI**

| Mice 516 and 518 | | | | |
| --- | --- | --- | --- | --- |
| Plate | cccDNA only | rcDNA only | Dual positivity | Total |
| 516P1 | 20 (100%) | 0 | 0 | 20 |
| 516P2 | 8 (100%) | 0 | 0 | 8 |
| 516P3 | 11 (55%) | 5 (25%) | 4 (20%) | 20 |
| 518P2 | 8 (73%) | 2 (18%) | 1 (9%) | 11 |
| 518P3 | 10 (77%) | 3 (23%) | 0 | 13 |
| 518P4 | 6 (75%) | 1 (12.5%) | 1 (12.5%) | 8 |
| 518P6 | 5 (71%) | 2 (29%) | 0 | 7 |
| Total | 68 (78%) | 13 (15%) | 6 (7%) | 87 |
